# AlphaFold2 Recovers Selected Motion Features but Misses Conformational Distributions in Five GPCRs

**DOI:** 10.64898/2026.11.27.769717

**Authors:** Joyita Faruk, Benjamin R. Cummins, George Glidden-Handgis

**Affiliations:** Program in Bioinformatics and Computational Biology, College of Interdisciplinary and Integrative Studies, Chulalongkorn University, Bangkok 10330, Thailand; Center of Excellence in Computational Molecular Biology, Faculty of Medicine, Chulalongkorn University, Bangkok 10330, Thailand; Department of Pharmacology, Biochemistry and Experimental Therapeutics, Louisiana State University Health Sciences Center, New Orleans, LA, USA; R. Ken Coit College of Pharmacy, University of Arizona, Tucson, AZ 85721, United States

**Keywords:** AlphaFold2, G protein-coupled receptors, Conformational ensembles, Molecular dynamics, Dihedral PCA

## Abstract

Protein structure prediction has advanced rapidly, but a single predicted model captures one arrangement of a protein that may adopt many. For G protein-coupled receptors (GPCRs), whose signaling depends on transitions between conformational states, the question is whether prediction methods can generate ensembles that reflect the range of structures a receptor explores. AlphaFold2 (AF2) can be steered toward structural diversity by subsampling its multiple sequence alignment (MSA) input, yet it remains unclear how the resulting ensemble compares with the conformational landscape sampled by molecular dynamics (MD) simulation: not only in which structures are produced, but in how they are distributed across conformational space. We address this by comparing AF2 ensembles at eight MSA depths against deposited apo MD simulations of five human class A GPCRs, with three replicate trajectories per receptor, using three complementary feature spaces and calibrated reference distributions. Most receptor-setting combinations assigned all predictions to one MD-derived cluster. At the 32:320 alignment cap, every prediction for four receptors exceeded the nearest-MD-frame reference threshold in 20 distance principal components. All 40 ensembles exceeded the random-frame reference for backbone torsional divergence from pooled MD, and 17 were within the reference range of contiguous 20-ns windows. Paired resampling supported improved Cartesian motion agreement at 32:320 relative to the deepest cap. A harmonic model of the MD mean exceeded the best AF2 subspace overlap in four receptors. AF2 captured selected motion features while sampling a restricted range of MD conformations.

## 1 Introduction

G protein-coupled receptors (GPCRs) adopt multiple conformations that can differ in ligand binding and intracellular signaling [25, 30]. An experimentally determined structure anchors one arrangement of the receptor, and a molecular dynamics (MD) trajectory can provide a complementary reference by showing which conformations a particular simulated system visits. An ensemble can expose binding-site geometries absent from a single structure, important when receptor conformation changes the accessibility or shape of a pocket used for docking [21].

AlphaFold2 (AF2) uses information from a multiple sequence alignment (MSA) to predict protein structures [14]. Subsampling the alignment can yield multiple structurally plausible models for receptors and transporters [1]. This motivates asking whether the resulting ensemble agrees with MD at three levels: the directions in which coordinates vary, the residues at which that variation is concentrated, and the distribution of structures across the conformational space sampled by MD.

Del Alamo and colleagues varied MSA depth and assessed recovery of alternative experimental conformations in transporters and GPCRs [1]. Other methods alter the evolutionary input by perturbing alignment columns (SPEACH_AF) or clustering homologous sequences (AF-Cluster) [28, 29]. Heo and Feig used templates grouped by activation state to direct AF2 toward active or inactive GPCR conformations [10]. Chiesa and colleagues benchmarked the use of active-state templates and explicit coupling partners [6]. Mitjavila-Doménech and colleagues used targeted MSA masking and evaluated binding-site variability against experimental structures and by virtual screening [21]. These studies establish routes to sampling alternative structures and provide baselines for interpreting the effect of MSA depth.

Monteiro da Silva and colleagues compared depth-subsampled AF2 predictions with Abl1 kinase simulations and used NMR to assess population changes in Abl1 and granulocyte–macrophage colony-stimulating factor [27]. Riccabona and colleagues benchmarked several AF2 ensemble methods against MD and NMR reference ensembles and reported that important minima in the reference landscapes were missed [24]. We focus on a common eight-depth experiment across five GPCRs. For each receptor, we compare Cartesian motion directions and residue fluctuation patterns with cluster occupancies and distributions in an MD-fitted backbone torsion space. The shared depth series allows us to examine whether these measures improve at the same settings.

We compare eight MSA depth settings across five well-characterized human GPCRs using deposited apo trajectories and harmonic normal modes as references. We use experimental endpoints to assess structural proximity and compare AF2 with MD using three feature spaces: aligned Cartesian coordinates, intramolecular distances, and circular backbone torsions. The latter two comparisons use representations fitted to MD, so changes in AF2 depth can be compared in a fixed reference space. By evaluating these quantities together, we identify settings at which motion agreement improves and quantify how much the conformational distributions still differ.

## 2 Methods

### 2.1 Receptor panel and MD data

The panel comprises five well-characterized human class A GPCRs: the adenosine A_2_*_A_* receptor (ADORA2A), the *β*_2_-adrenergic receptor (ADRB2), cannabinoid receptor 1 (CNR1), the muscarinic acetylcholine receptor M_2_ (CHRM2), and the *δ*-opioid receptor (OPRD1). Table 1 provides the sequences, deposited simulation accessions, and experimental landmarks.

**Table 1:** Receptor panel. Structure identifiers are ordered inactive/active and link to their PDB records. The C*α* and torsion counts refer to the Cartesian selection and primary dihedral selection.

| Receptor | UniProt | MD accession | PDB endpoints | Runs | C*α* | Torsions |
|---|---|---|---|---|---|---|
| ADORA2A | P29274 | GPCRmd 49 | 4EIY [18] / 5G53 [4] | 3 | 263 | 464 |
| ADRB2 | P07550 | GPCRmd 11 | 2RH1 [5] / 3P0G [23] | 3 | 256 | 432 |
| CNR1 | P21554 | GPCRmd 163 | 5U09 [26] / 5XRA [13] | 3 | 255 | 488 |
| CHRM2 | P08172 | GPCRmd 72 | 3UON [9] / 4MQT [16] | 3 | 273 | 532 |
| OPRD1 | P41143 | GPCRmd 73 | 4N6H [8] / 6PT3 [7] | 3 | 264 | 350 |

We restricted the MD reference to deposited apo simulations across all five receptors to hold ligand condition consistent. GPCRmd is a public database of standardized molecular dynamics simulations for G protein-coupled receptors, providing curated trajectories with consistent force fields and protocols that enable direct comparison across receptor subtypes [25]. The GPCRmd simulation-type label denotes an unbiased NVT protocol for studying sodium interactions [25]. The ligand condition refers to the simulated system; we separately recorded the activation state of the starting PDB structure (Table S1). CHRM2 used coordinates derived from active 4MQT, whose experimental structure contains iperoxo and LY2119620 [16]. Both compounds were absent from the deposited apo simulation. OPRD1 used coordinates derived from inactive 4N6H [8]. All five original GPCRmd records specify ACEMD, CHARMM36m (February 2016), a POPC bilayer, TIP3P water and 4-fs integration steps.

We analyzed three replicates from each of the five GPCRmd records. The third CHRM2 replicate supplied 2,250 frames, so we used the first 2,250 frames in each CHRM2 replicate (450 ns per replicate). The remaining replicates each supplied 2,500 frames. Cartesian and distance-feature analyses discarded the first 25 ns (125 frames) from each replicate and retained 34,875 frames at stride one. Dihedral PCA used all 36,750 frames after the CHRM2 length adjustment. The time scale uses the 200-ps interval listed in the deposits, consistent with approximately 500 ns divided by 2,500 stored frames. The raw GPCRmd XTC headers increment by 200,000 in the time field. Read as picoseconds, this is 1,000 times the deposited interval, so we used frame indices and the verified 200-ps spacing. Table S2 lists the trajectory files.

All analyses used receptor-only coordinates from the deposited GPCRmd trajectories. For ADORA2A, ADRB2, and CNR1, we used existing receptor-only copies of those trajectories. For CHRM2 and OPRD1, we extracted receptor segments from the deposited full-system files after checking PSF and PDB agreement at the selected atom indices. Receptor residue identities were checked against UniProt sequences. The resulting topologies contained 296 receptor C*α* atoms for CHRM2 (segments P0 and P1) and 303 for OPRD1 (P0).

For the main Cartesian and distance-feature analyses, we mapped structures to human UniProt numbering. We removed fusion and non-receptor chains from the experimental endpoints, retained the deposited receptor coordinates, and selected shared positions in the MD topology, AF2 structures and both endpoints after excluding receptor-specific terminal and third intracellular loop segments. The active OPRD1 endpoint (6PT3) is a thermostabilized construct [7] with nine sequence differences relative to human OPRD1 (Section S2). The CNR1 active endpoint is 5XRA, the AM11542-bound receptor [13]. The retraction notice for the earlier report of this structure concerns cell-based cAMP measurements [12], and the 2025 republication reports the same structure accession.

### 2.2 AlphaFold2 prediction design

We used ColabFold [20] with the five alphafold2_ptm models, three recycles, and dropout enabled at inference. Each receptor used seeds 1–20 at each of eight max-msa settings: 512:5120, 256:2560, 128:1280, 64:640, 32:320, 16:160, 8:80, and 1:2. The two values give the caps for clustered and extra MSA sequences. We reused one precomputed ColabFold A3M per receptor across all caps and seeds. These settings produced 100 unrelaxed models per receptor and depth (4,000 predictions in total). The archived prediction command did not enable the ColabFold template option. The original A3Ms contained 3,648–15,271 records including the query. Deduplicating aligned rows after removing lowercase insertion characters gave 3,592–15,075 unique sequences (Table S6). At 512:5120, CNR1 could supply at most 512 clustered and 3,080 extra rows. All other receptor–cap combinations had enough unique rows to reach the configured limits.

### 2.3 Cartesian motion and endpoint proximity

We superposed each structure to the inactive experimental reference over the common C*α* selection using Kabsch alignment [15]. We fitted principal component analysis (PCA), which decomposes an ensemble’s coordinate covariance matrix into orthogonal modes ranked by the variance they capture [2], separately to pooled MD frames and to each AF2 ensemble. For the leading *k* = 10 components, we used the root mean square inner product (RMSIP) to measure directional subspace overlap:

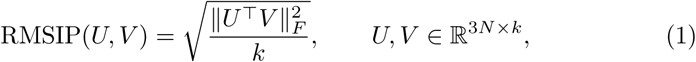

where *U* and *V* contain the respective orthonormal PCA modes and *N* is the number of selected residues. The Pearson correlation of per-residue root mean square fluctuations (RMSF) compares the spatial pattern of fluctuations about each ensemble’s mean. We calculated pairwise MD–MD RMSIP across all three replicate pairs for each receptor, following the use of subspace comparisons to assess MD sampling [11]. An anisotropic network model (ANM) of the aligned MD mean allowed for a harmonic comparison, using a 15 Å cutoff, a uniform spring constant, and ten nonzero modes [3]. We also built an ANM on each aligned AF2 ensemble mean using the same parameters and measured its RMSIP to the MD PCA basis. As a diagnostic of slow drift, we measured the cosine content of each replicate’s projection onto the pooled MD PC1 and averaged over the three replicates [11].

We report mean pLDDT across models and selected residues [14]. For each experimental endpoint, we report the minimum C*α* RMSD among the 100 models after transforming structures into the same inactive reference frame. This measures the proximity of the closest sampled structure to a given reference.

### 2.4 Paired resampling across MSA settings

We calculated 500 draws for each resampling scheme. For AF2, we sampled the 20 seed groups with replacement within each receptor, keeping all five model indices for each selected seed. For MD, we partitioned each trajectory into nonoverlapping blocks of either 125 or 250 frames (25 or 50 ns) and drew the same number of complete blocks with replacement within each trajectory. At 50 ns, the trailing 125 frames per replicate were omitted from block resampling and retained in the observed estimates. Seed-only draws held MD fixed, MD-only draws held AF2 fixed, and joint draws resampled both. We used the same seed or block draw across settings within a receptor and recalculated PCA and RMSF for each resampled ensemble. For panel contrasts, we calculated the difference within each draw and averaged equally across the five receptors. We report pointwise bootstrap percentiles (2.5th and 97.5th) for differences between 32:320 and other settings.

### 2.5 Distance-based cluster assignments

For each receptor, we standardized pairwise C*α* distances using MD feature means and standard deviations, and fitted a 20-component PCA to the standardized MD distances. We fitted *k*-means with five clusters on the first three distance PCs [19]. AF2 models were transformed using the MD scaler and PCA and assigned to the fitted clusters. For each source we counted the fraction assigned to each cluster. Cluster indices are local to each receptor and depend on the MD reference and the chosen partition.

To assess whether a cluster assignment coincided with proximity to MD, we computed Euclidean distance from each prediction to its nearest stored MD frame in three PCs and in all 20 fitted PCs. The MD-to-MD reference used each MD frame as a query, excluding frames within 25 ns in the same trajectory, including the query itself. The same MD-fitted scaler and PCA were used throughout. We report the fraction of predictions with distances above the 95th percentile of that reference. For CHRM2, we also compared cluster agreement between pairs of predictions with the same seed but different model indices and pairs with the same model index but different seeds.

### 2.6 Circular backbone dihedral PCA

We matched backbone *ϕ* and *ψ* angles by canonical residue identity and retained torsions with their defining atoms and contiguous backbone segments (peptide C–N distances of 0.9–2.2 Å) (Table 1). The primary set retained available torsions whose four defining atoms belong to Cartesian residues, with a separate MD PCA fit for each receptor. Coverage varies across receptors and is reported in Table S7. The primary set required the defining atoms and peptide bond to pass the geometry checks in every MD frame and AF2 model. For sensitivity, we repeated the MD reference calculations using all MD-eligible torsions, including angles that fail the AF2 checks. We calculated only MD reference distributions for the broader set. Each angle *θ* was encoded as (sin *θ,* cos *θ*) to preserve continuity at the period boundary [22]. For each receptor we fitted covariance PCA to the pooled MD torsion features. We centered AF2 with the MD feature mean and projected it onto the same first two dPCs.

We used marginal MD octiles on each axis to define a shared 8 *×* 8 bin grid, added 0.1 to every bin count for both sources, and normalized the histograms to probability vectors *P* and *Q*. We measured the Jensen–Shannon divergence (JSD), a symmetric and bounded measure of the dissimilarity between two probability distributions [17], in bits,

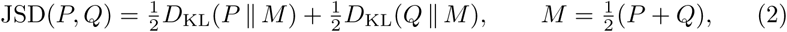

with base-2 logarithms. The theoretical ceiling was the maximum JSD across the 64 histograms that concentrate all 100 predictions in one bin, applying the same pseudocount. For the MD reference, we computed JSD between each 100-frame sample and the full pooled MD histogram using the same axes, bin edges and pseudocount. We evaluated 1,000 random sets, sampled without replacement within each draw, and all overlapping 100-frame windows wholly within a replicate. Each window represents approximately 20 ns. There were 7,203 windows per receptor (6,453 for CHRM2). The random sets measure differences expected from sampling across pooled MD, while contiguous windows capture how a short segment can differ from the pool. We quantified between-replica variance as the fraction of pooled score variation attributable to differences between replicate means.

## 3 Results

### 3.1 Cluster concentration can coexist with large distances to MD

In 26 of 40 receptor–setting combinations, all 100 AF2 predictions were assigned to one MD-derived cluster. At 32:320, all predictions for each of ADORA2A, ADRB2, CNR1, and OPRD1 fell in one cluster. Those clusters contained 22.3%, 26.2%, 20.0%, and 13.2% of the respective pooled MD frames. All ADRB2 predictions at the seven caps from 512:5120 through 8:80 were assigned to C4 (Fig. 1). CHRM2 predictions at 32:320 split between C0 (73) and C4 (27).

**Fig. 1:**
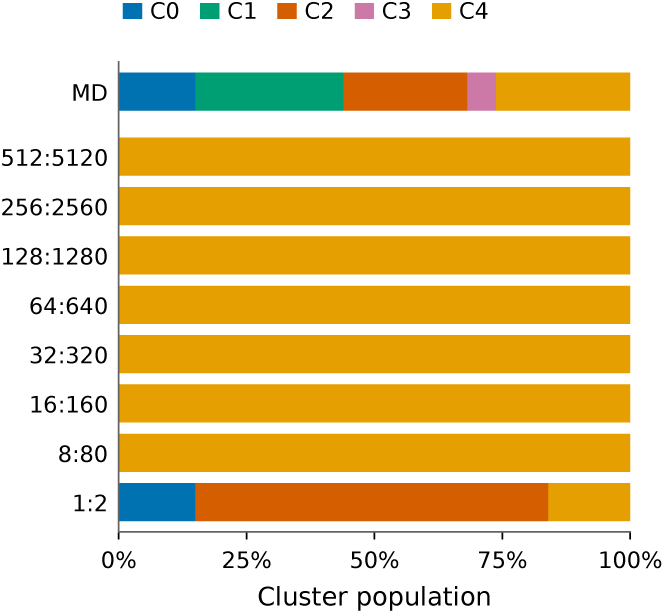
ADRB2 assignments to the five clusters fitted in MD C*α* distance space. MD frames occupy all five clusters. AF2 predictions concentrate in C4 from 512:5120 through 8:80. Blue, green, vermilion, pink and orange segments represent clusters C0, C1, C2, C3 and C4, respectively.

At 32:320, 0%, 28%, and 8% of ADORA2A, CHRM2, and OPRD1 predictions exceeded the MD-to-MD 95th-percentile reference in three distance PCs. In 20 PCs, all predictions exceeded the threshold for these three receptors. All CNR1 predictions at this setting were assigned to C1, and 97% and 100% exceeded the reference in three and 20 PCs, respectively. In 20 PCs, 100% of CNR1 predictions exceeded the reference at every cap, and the fraction for OPRD1 ranged from 99 to 100%. ADRB2 had 12% and 13% above the threshold at 32:320 in three and 20 PCs, respectively (Table 2).

**Table 2:** Fraction of AF2 predictions with nearest-MD distances exceeding the 95th percentile of the temporally excluded MD-to-MD reference. Percentages use 100 models per depth.

| Receptor | 3 PCs at 32:320 | 20 PCs at 32:320 | 20 PCs, all caps |
|---|---|---|---|
| ADORA2A | 0% | 100% | 100–100% |
| ADRB2 | 12% | 13% | 7–100% |
| CNR1 | 97% | 100% | 100–100% |
| CHRM2 | 28% | 100% | 100–100% |
| OPRD1 | 8% | 100% | 99–100% |

In CHRM2 at 32:320, cluster agreement was 85.2% for pairs with the same model index across seeds and 55.0% for pairs with different model indices within a seed. Nineteen of the 20 predictions from model index 2 were assigned to C4, and all 20 from model index 3 were assigned to C0. This comparison is descriptive.

### 3.2 Dihedral distributions differ from pooled MD

AF2-to-MD JSD ranged from 0.507 to 0.847 bits. All 40 comparisons exceeded the random-frame P95, and 17 were at or below the 20-ns-window P95 (Table S9, Fig. 2). Between-replica differences accounted for 85% of MD dPC1 variance in CNR1, 78% in ADORA2A, and 61% in CHRM2. The corresponding shares in ADRB2 and OPRD1 were 22% and 16%.

**Fig. 2:**
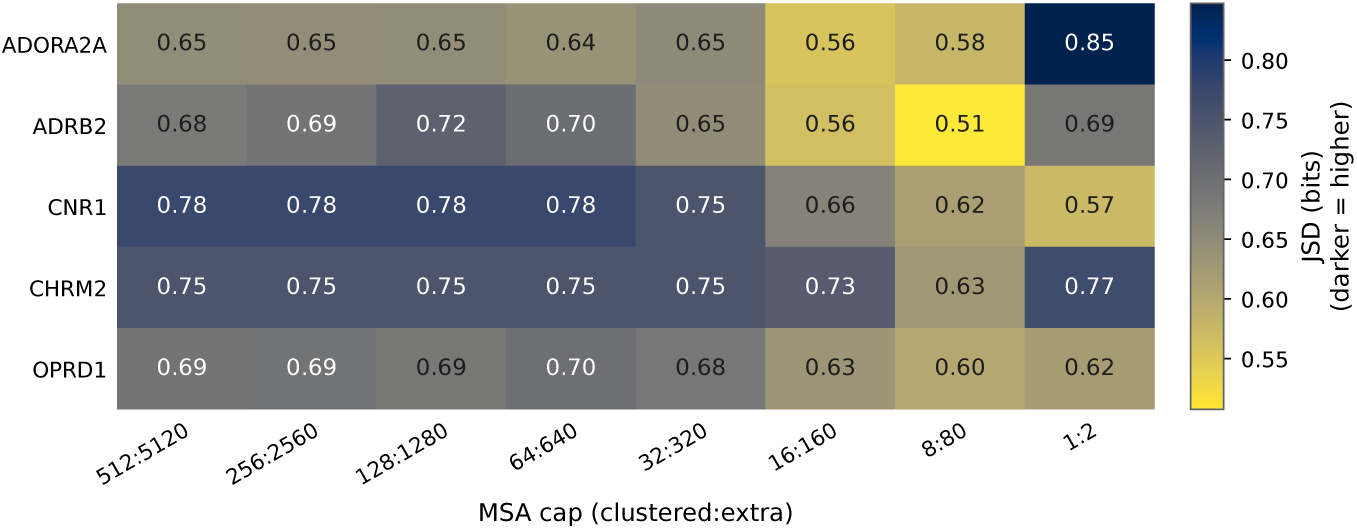
Jensen–Shannon divergence between projected MD and AF2 torsional distributions across the panel. The primary set retains torsions whose defining atoms lie within the Cartesian residue set and whose peptide C–N distance stays within 0.9–2.2 Å in every MD frame and AF2 model. Axes were fitted separately to MD for each receptor. Darker cells indicate higher divergence in bits.

CHRM2 retained 532 torsions, with JSD ranging from 0.628 to 0.766 bits. At 16:160, where Cartesian RMSF correlation peaked at 0.802, JSD was 0.735 bits, above the contiguous-window P95 of 0.704 bits and the random-frame P95 of 0.111 bits. AF2 variance along dPC1 and dPC2 was 0.036% and 0.042% of MD variance, respectively (Fig. 3). The primary OPRD1 analysis retained 350 of 528 possible angles. All 178 exclusions arose from out-of-range AF2 peptide bonds (Table S7). These angles accounted for 27.7% of dPC1 squared loading in the broader MD-only projection. The primary and broader 20-ns-window P95 values were 0.651 and 0.689 bits, respectively. The random-frame P95 values were 0.123 and 0.101 bits, respectively.

**Fig. 3:**
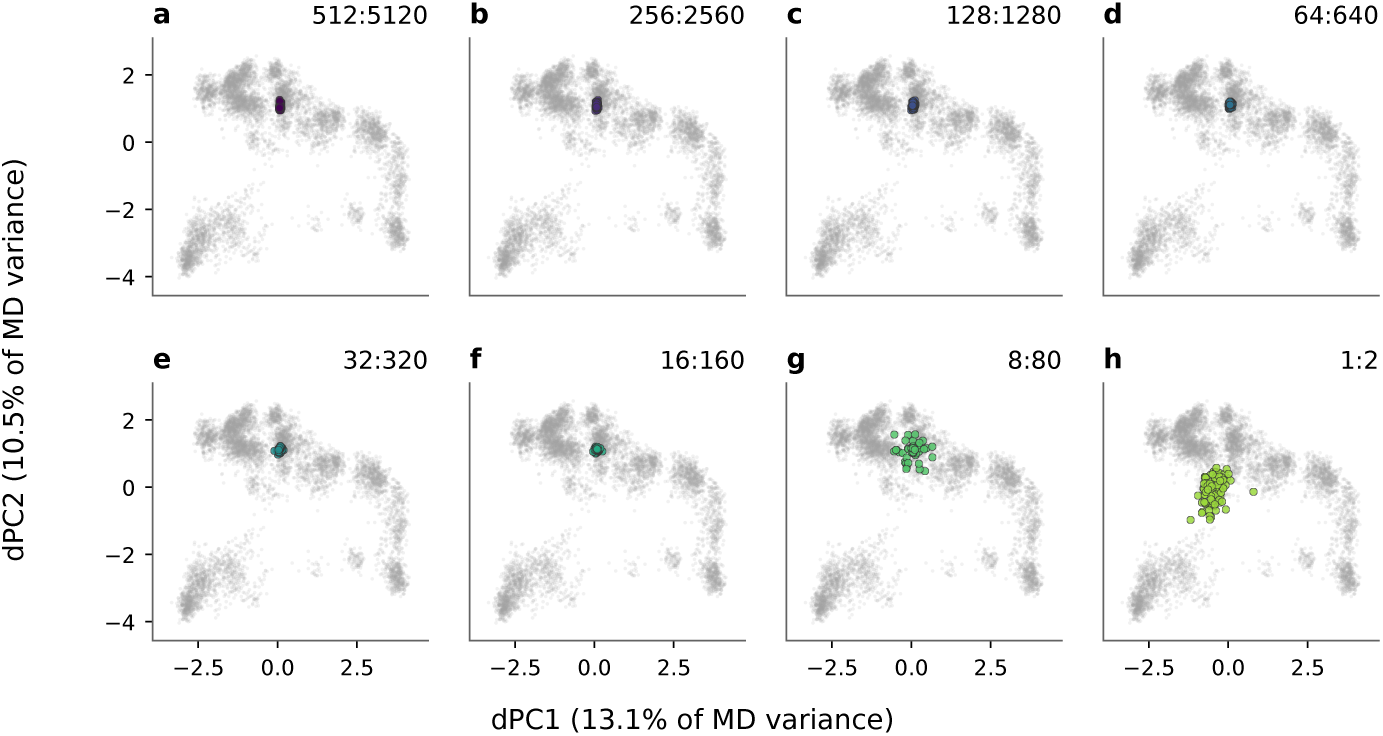
CHRM2 backbone dihedral PCA with the 532 primary torsions. MD frames (gray) and AF2 models are projected onto the first two dPCs fitted to pooled CHRM2 MD. Each panel shows the 100 AF2 models at one MSA cap; AF2 models are coloured by MSA cap, from darkest at 512:5120 to lightest at 1:2.

### 3.3 Motion agreement improves over the deepest setting

Panel mean RMSIP increased from 0.568 at 512:5120 to 0.594 at 32:320, and mean RMSF correlation increased from 0.467 to 0.508 (Table 3, Fig. 5). In the joint bootstrap with 50-ns MD blocks, the paired differences were +0.026 [0.011, 0.038] for RMSIP and +0.041 [0.009, 0.066] for RMSF correlation. The intervals were positive against 64:640 at both block lengths and included zero against 16:160 (Table 4). The seed-only and MD-only intervals also supported gains over 512:5120. Against 16:160, the joint bootstrap medians were smaller than the observed differences, especially for RMSIP (Table S8). Peak RMSIP occurred at 8:80 for ADORA2A, 256:2560 for ADRB2, 32:320 for CNR1, and 16:160 for CHRM2 and OPRD1 (Fig. 4).

**Fig. 4:**
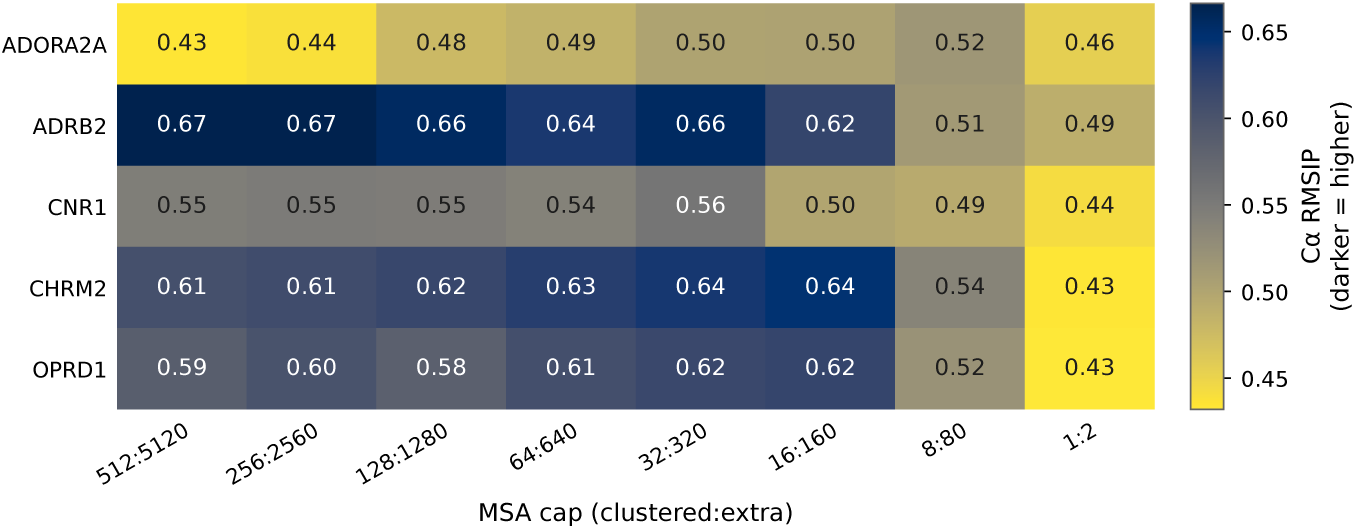
Cartesian AF2–MD subspace agreement. Each value is the RMSIP between the ten leading AF2 and MD C*α* covariance modes for that receptor. Darker cells indicate higher C*α* RMSIP.

**Fig. 5:**
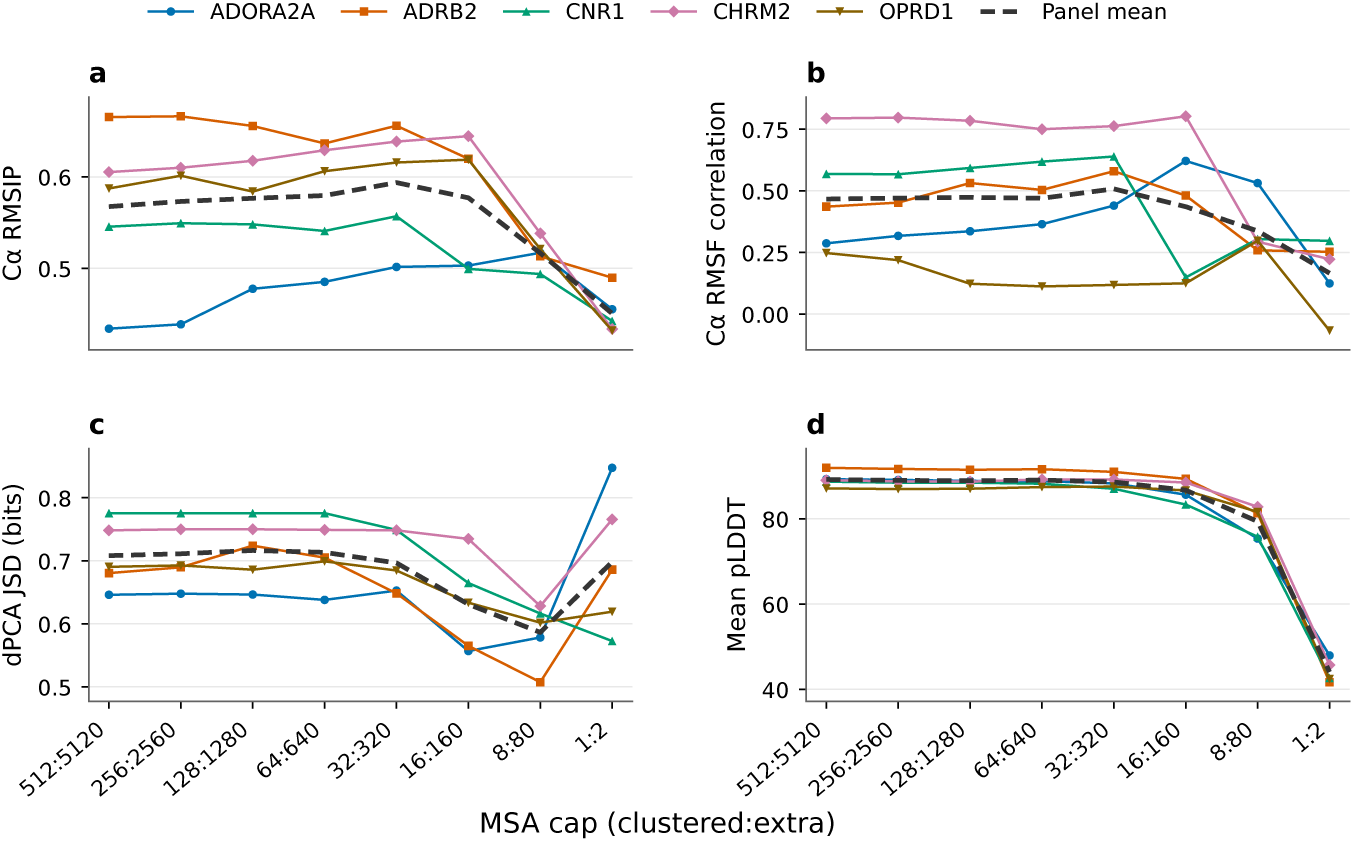
Agreement metrics across the eight MSA caps: (a) Cartesian C*α* RMSIP, (b) C*α* RMSF correlation, (c) dPCA JSD in bits, and (d) mean pLDDT. Thin coloured lines show the five receptors, and the thick dashed line shows the unweighted mean across receptors (Table 3).

**Table 3:** Unweighted means across the five receptors. The dPCA JSD column uses the primary shared-residue torsions and is in bits.

| MSA caps | Cartesian RMSIP | RMSF correlation | pLDDT | dPCA JSD |
|---|---|---|---|---|
| 512:5120 | 0.568 | 0.467 | 89.25 | 0.708 |
| 256:2560 | 0.573 | 0.470 | 89.03 | 0.711 |
| 128:1280 | 0.577 | 0.474 | 88.95 | 0.716 |
| 64:640 | 0.580 | 0.470 | 89.09 | 0.713 |
| 32:320 | 0.594 | 0.508 | 88.65 | 0.697 |
| 16:160 | 0.577 | 0.436 | 86.72 | 0.631 |
| 8:80 | 0.517 | 0.337 | 79.39 | 0.586 |
| 1:2 | 0.451 | 0.166 | 44.09 | 0.698 |

**Table 4:**
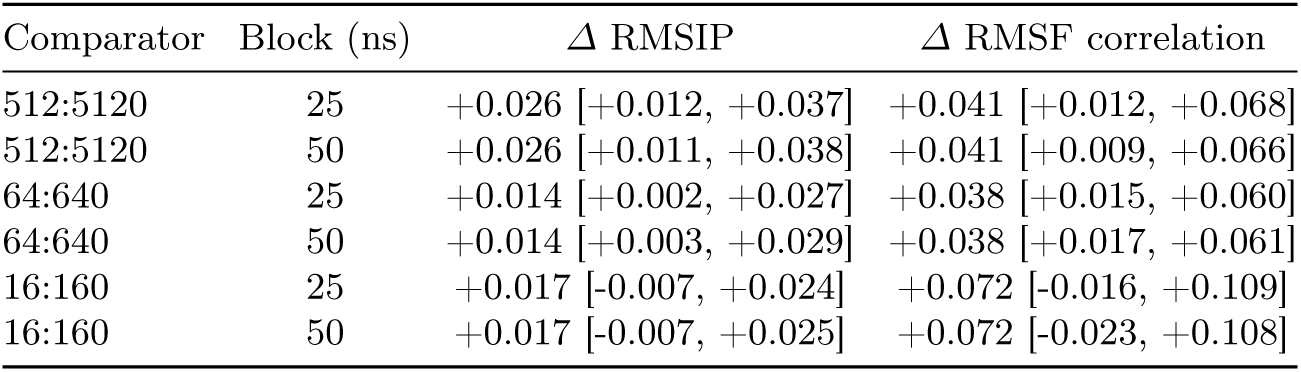
Paired differences in fixed-panel means (32:320 minus comparator). Brackets give the 2.5th and 97.5th percentiles of 500 joint seed and within-trajectory block bootstrap draws. Intervals are pointwise. Table S8 reports the bootstrap medians and separate resampling schemes.

The MD-mean ANM exceeded the best AF2 RMSIP in four receptors. The comparisons were ADORA2A (0.655 versus 0.517), CNR1 (0.574 versus 0.557), CHRM2 (0.652 versus 0.645), and OPRD1 (0.779 versus 0.619). ADRB2 had higher AF2 RMSIP (0.666 versus 0.647). The mean pairwise MD replica overlap exceeded the best AF2–MD overlap in all five receptors (Table S3). For ANMs built on AF2 means, the widest RMSIP range across the seven caps through 8:80 was 0.047 in OPRD1. Overlap fell at 1:2 in all five receptors (Table S5). Mean per-replica MD PC1 cosine content ranged from 0.029 for OPRD1 to 0.216 for ADRB2 (Table S5).

### 3.4 Endpoint proximity degrades at the shallowest setting

At 1:2, mean pLDDT fell to 44.09 across the panel. Even the closest predictions lay 6.96–15.10 Å from the inactive endpoints and 7.08–15.22 Å from the active endpoints (Table S4). For CHRM2, the minimum whole-core C*α* RMSD to active 4MQT was 0.86 Å at 512:5120. In the deposited coordinates the Arg121–Glu382 C*α* separation is 15.76 Å in 4MQT and 14.09 Å in inactive 3UON. 4MQT lacks the Glu382 carboxylate oxygen coordinates, so a directly comparable side-chain distance is unavailable. The minimum RMSD summarizes one model, whereas the descriptor plots show all models at each cap. The 1:2 ensembles also produced broad tails in the TM3–TM6 distances across the panel (Figs. S5–S9).

## 4 Discussion

AF2 predictions often occupied a small fraction of the conformational space represented by the pooled MD trajectories. The distance and torsion analyses help explain what a shared cluster label can conceal. CNR1 predictions at 32:320 shared one cluster label. Their nearest-MD distances exceeded the MD-to-MD reference P95 for 97% of predictions in three distance PCs and 100% in 20 distance PCs. CHRM2 showed that high residue fluctuation correlation can coexist with torsional divergence above the 20-ns-window reference.

The two MD subsampling references answer different questions. Random frames distributed over the trajectories reproduce the pooled histogram much more closely than short contiguous windows do. AF2 exceeded the random-frame reference in every comparison. In 17 of 40 comparisons its divergence from pooled MD was within the reference range of contiguous 20-ns MD windows. This is consistent with predicting structures from a restricted part of the sampled space, and the calibrated JSD should be interpreted alongside AF2 spread and distance to MD frames. AF2 sampling frequencies reflect the prediction design, including the dependence on model index seen in CHRM2. MD frame frequencies reflect the simulation conditions and finite sampling [11]. Neither sample establishes equilibrium populations for the receptors. CHRM2’s MD reference begins from an active receptor geometry under apo conditions. The large between-replica share of dPC1 variance in three receptors shows how much of the pooled distribution can be missed when using only one replicate.

RMSIP measures overlap of directions and gives no weight to the variance along those directions. A harmonic ANM built from the MD mean provided larger overlap than any AF2 depth for four receptors. Because that ANM uses the MD mean structure, it is a reference for how much overlap simple geometry can yield when the MD mean is known. Harmonic modes from AF2 ensemble means were less sensitive to the MSA cap over the seven settings through 8:80, even as the AF2 conformational distributions varied. The joint bootstrap supports improved panel agreement at 32:320 relative to 512:5120 under the sampled trajectories, while the 16:160 comparison and receptor-specific peaks leave the ranking dependent on the comparison.

Del Alamo and colleagues reported that the depth that best recovered alternative experimental structures varied among membrane proteins [1]. Our results extend this observation by distinguishing depth effects on three quantities that do not necessarily move together: endpoint proximity, directional overlap, and ensemble distributions. The limited cluster and torsion coverage is consistent with the gaps in ensemble recovery reported by Riccabona and colleagues [24]. Monteiro da Silva and colleagues found that subsampled AF2 could qualitatively track population changes for particular well-populated states [27]. Our comparison asks a different question: how closely does the unweighted distribution of predictions at a single depth resemble the full conformational landscape sampled by the reference trajectories?

That question matters because the promise of structure-prediction ensembles is not simply to generate plausible conformations (conventional sampling methods already do that) but to do so without the computational cost of explicit simulation. The practical value of such an ensemble depends on what it reproduces and what it does not. Our results show that MSA subsampling can recover the principal directions of coordinate fluctuation with moderate fidelity and can produce models whose residue-level flexibility patterns correlate with those seen in MD. These are useful properties: a set of AF2 models that captures the dominant motion axes of a receptor could serve as a rapid first-pass ensemble for applications such as ensemble docking, where sampling the right directions matters more than matching a population distribution.

At the same time, our multi-space comparison reveals what a single metric can conceal. A prediction set may share a cluster label with the dominant MD population yet sit far from any MD frame within that cluster. It may correlate well with MD residue fluctuations while diverging substantially in backbone torsion distributions. The gap between directional agreement and distributional agreement is the central finding of this study: AF2 ensembles at moderate MSA depths capture aspects of how GPCRs move without faithfully reproducing where in conformational space the receptor spends its time. This distinction has practical implications. For tasks that depend on the direction and location of flexibility (identifying which regions of a binding pocket are mobile) these ensembles may be informative. For tasks that depend on the relative populations of distinct conformational states, like predicting which conformation predominates under a given condition, or weighting docked poses by state occupancy, the current ensembles are insufficient.

The harmonic normal-mode comparison reinforces this interpretation. That a simple elastic network built on the MD mean structure exceeded the best AF2 subspace overlap in four of five receptors suggests that the directional information AF2 captures is, in part, already encoded in the equilibrium geometry of the fold. What MSA subsampling adds beyond this geometric baseline is structural diversity: a spread of models rather than a single structure. However, as the distance and torsion analyses show, that spread covers a restricted part of the MD-sampled space and is weighted differently from MD.

## 5 Conclusions

This study asked whether AlphaFold2 ensembles generated by MSA subsampling reproduce not just individual conformations but the conformational distributions observed in molecular dynamics simulations of GPCRs. The answer is qualified: moderate subsampling improves agreement in the directions of coordinate variation, and joint resampling supports a panel-level improvement at 32:320 over the deepest tested setting, although 32:320 was not clearly separated from 16:160. But cluster concentration, nearest-frame distances, and backbone torsion divergence consistently show that these ensembles sample a restricted and differently weighted portion of the conformational space visited by MD. The gap between capturing motion directions and recovering conformational distributions is not a failure of a particular depth setting; it appears across the entire series. Closing it will likely require methods that go beyond varying the evolutionary input to AlphaFold2 and instead address how predicted structures are distributed across the energy landscape. Until then, these ensembles are best understood as structurally diverse but distributionally incomplete samples of receptor flexibility.

## 6 Limitations and Future Work

Bootstrap intervals condition on the five receptors and the available simulations. Blocks were resampled within trajectories, so the intervals do not cover variation across independent trajectories or across receptors. The reference contains three finite, temporally autocorrelated trajectories per receptor. Five or more independent replicates are increasingly expected in MD studies; the GPCRmd records used here provide three per receptor, which limits how precisely between-replicate variation can be estimated. The apo design controls ligand presence across receptors, while starting conformation varies across the panel. Because the CHRM2 reference starts from an agonist-bound active structure with the ligands removed, part of its AF2–MD divergence may reflect relaxation from that starting state; the cluster-concentration and torsional-divergence findings do not depend on CHRM2. The data cannot establish how either AF2 or MD distributions would change with ligand binding or an alternative MD starting conformation. The 25- and 50-ns analyses test sensitivity to these block lengths, and the depth contrasts are pointwise and exploratory because 32:320 was selected from the observed depth series.

Distance and cluster comparisons depend on the chosen features and number of components. The nearest-neighbor analysis holds the MD-fitted projection fixed and allows AF2 models to query all MD frames, while MD queries exclude temporally nearby frames in the same trajectory. The dPCA distributions describe the first two torsional components and depend on the feature selection and histogram settings. The MD calibration samples share a fitted projection with the pooled reference. They quantify differences within the available trajectory pool rather than establish independent out-of-sample thresholds.

Endpoint RMSD is dependent on alignments and experimental constructs. Nine endpoint entries predate the 30 April 2018 PDB release cutoff for AF2 training [14]. The active OPRD1 endpoint 6PT3 was released in December 2019, after the cutoff, and related structures could have been available before it. The study does not establish training-record membership or its effect on endpoint agreement. The primary OPRD1 dPCA retains 350 of 528 angles. The excluded angles fail the peptide-bond criterion in at least one AF2 prediction and account for 27.7% of squared dPC1 loading in the broader MD set. The separation of replicate scores in torsional space indicates incomplete sampling of the pooled MD distribution.

Four trends remain to be tested on a held-out set of receptors: concentration in single MD-derived clusters, nearest-frame distances beyond the MD reference, torsional divergence above the random-frame reference, and the MD-mean ANM matching or exceeding AF2 overlap.

## Data and Software Availability

The GPCRmd records listed in Tables 1 and S2 provide the MD trajectories. Replicate 1 and the topology files are public. Replicates 2–3 require a free GPCRmd account. Analysis code, configuration, and a Google Colab test that runs the pipeline on public data are available at https://github.com/JoyitaF/gpcr-af2-md-ensembles. The AF2 alignments and predicted models are available on Zenodo at https://doi.org/10.5281/zenodo.24592084.

## Acknowledgement

Joyita Faruk is a recipient of the Chulalongkorn Leaders in International Networks and Knowledge (Chula LINK) Scholarship, supported by Chulalongkorn University (Agreement No. 2026-1-20-040). We thank the organizers of CompBio Asia 2026, a two-week computational biology workshop held at the National University of Singapore and supported by NSF awards 1953405 and 2420222, for external review and project guidance. We thank Julian Perez for his contributions to the initial project at CompBio Asia 2026. We thank the GPCRmd consortium and contributing researchers for making the simulations publicly available. The CU-AIM cluster at Chulalongkorn University, accessed through the Center of Excellence in Computational Molecular Biology (CMB@CU), was used for AlphaFold2 predictions and MD trajectory analyses. Claude Code (Anthropic) and ChatGPT (OpenAI) assisted in writing the experiment code and visualization scripts and in proofreading and grammar editing of the manuscript. The authors reviewed all code and text and take full responsibility for the content.

## Supporting Information

### S1 Trajectory provenance and receptor-level scores

**Table S1:** Apo MD reference systems. The activation state describes the source structure. Run counts refer to the files analyzed.

| Receptor | GPCRmd record | Starting PDB (state) | Runs used |
|---|---|---|---|
| ADORA2A | 49 | 5IU4 (inactive) | 3 |
| ADRB2 | 11 | 2RH1 (inactive) | 3 |
| CNR1 | 163 | 5U09 (inactive) | 3 |
| CHRM2 | 72 | 4MQT (active) | 3 |
| OPRD1 | 73 | 4N6H (inactive) | 3 |

Tables S1–S4 report source structures, trajectory files and receptor-level summaries. The complete depth means in Table 3 give each receptor equal weight and were calculated from the five-receptor combined results.

**Table S2:** GPCRmd trajectory files analyzed (three replicates per receptor). Replicate 3 of CHRM2 has 2,250 frames; all CHRM2 replicates were truncated to 2,250 frames.

| Receptor | Source XTC files |
|---|---|
| ADORA2A | 10504_trj_49.xtc, 10505_trj_49.xtc, 10506_trj_49.xtc |
| ADRB2 | 10185_trj_11.xtc, 10186_trj_11.xtc, 10187_trj_11.xtc |
| CNR1 | 11516_trj_163.xtc, 11517_trj_163.xtc, 11518_trj_163.xtc |
| CHRM2 | 10705_trj_72.xtc, 10706_trj_72.xtc, 10707_trj_72.xtc |
| OPRD1 | 10713_trj_73.xtc, 10714_trj_73.xtc, 10715_trj_73.xtc |

### S2 Experimental constructs and additional diagnostics

In canonical OPRD1 numbering, the 6PT3 substitutions are G73V, N90S, D95G, K108D, N131S, S143C, G268V, A309I, and E323K [7]. The native residue identities in the AF2 and MD selections were retained for their own analyses.

### S3 Where backbone torsion coverage is lost

For OPRD1, no retained angle is centered at residues 41–43, 49, 52, 66, 73, 80–81, 85, 111, 118, 128–129, 155, 162, 166, 173, 177–178, 193–194, 197–199, 210, 226–227, 267, 276, 292–293, 318, or 323–327. All 528 OPRD1 candidate torsions passed MD geometry checks across the three trajectories. For 178 of them, the defining peptide C–N distance fell outside 0.9–2.2 Å in at least one of the 800 AF2 models, so those torsions were excluded from the primary shared feature set. The broader MD-only reference uses all 528 angles. Its random-frame P95 was 0.101 bits, compared with 0.123 bits for the primary selection.

**Table S3:**
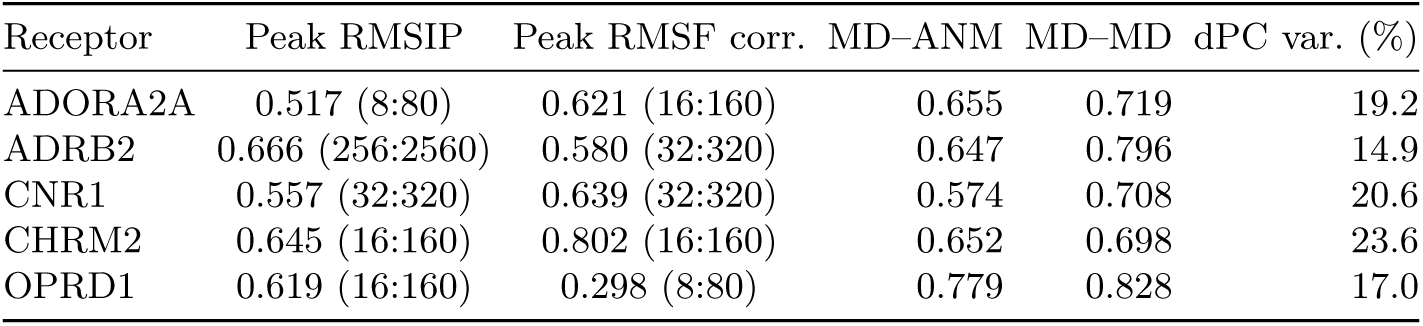
Observed per-receptor maxima, with MSA setting in parentheses. MD–ANM compares the MD mean ANM to MD PCA. MD–MD is the mean pairwise replica RMSIP. dPC variance is the percentage captured by the first two MD-derived dPCs.

| Receptor | Peak RMSIP | Peak RMSF corr. | MD–ANM | MD–MD | dPC var. (%) |
|---|---|---|---|---|---|
| ADORA2A | 0.517 (8:80) | 0.621 (16:160) | 0.655 | 0.719 | 19.2 |
| ADRB2 | 0.666 (256:2560) | 0.580 (32:320) | 0.647 | 0.796 | 14.9 |
| CNR1 | 0.557 (32:320) | 0.639 (32:320) | 0.574 | 0.708 | 20.6 |
| CHRM2 | 0.645 (16:160) | 0.802 (16:160) | 0.652 | 0.698 | 23.6 |
| OPRD1 | 0.619 (16:160) | 0.298 (8:80) | 0.779 | 0.828 | 17.0 |

**Table S4:** Minimum endpoint C*α* RMSD (Å). The first two columns give the best observed distance across depths and its depth. The last two give distances at 1:2.

| Receptor | Best inactive | Best active | Inactive at 1:2 | Active at 1:2 |
|---|---|---|---|---|
| ADORA2A | 1.07 (512:5120) | 1.34 (512:5120) | 7.85 | 8.25 |
| ADRB2 | 1.05 (256:2560) | 0.98 (256:2560) | 6.96 | 7.08 |
| CNR1 | 1.77 (16:160) | 1.52 (512:5120) | 9.80 | 9.78 |
| CHRM2 | 1.44 (16:160) | 0.86 (512:5120) | 15.10 | 15.22 |
| OPRD1 | 1.02 (64:640) | 1.58 (16:160) | 7.65 | 7.26 |

**Table S5:** RMSIP between ANMs of the AF2 ensemble means and MD Cartesian PCA, with the range over the seven caps from 512:5120 to 8:80 and the value at 1:2. The last column is the mean per-run MD PC1 cosine content.

| Receptor | 512:5120 through 8:80 | 1:2 | Cosine content |
|---|---|---|---|
| ADORA2A | 0.558–0.573 | 0.344 | 0.123 |
| ADRB2 | 0.630–0.653 | 0.451 | 0.216 |
| CNR1 | 0.570–0.579 | 0.426 | 0.137 |
| CHRM2 | 0.590–0.602 | 0.300 | 0.105 |
| OPRD1 | 0.624–0.670 | 0.422 | 0.029 |

**Table S6:** Input A3M records, including the query sequence, and unique aligned rows after deduplication. Only CNR1 has fewer unique rows than the 5,632 requested at 512:5120.

| Receptor | ADORA2A | ADRB2 | CNR1 | CHRM2 | OPRD1 |
|---|---|---|---|---|---|
| Input records | 10,620 | 11,678 | 3,648 | 15,271 | 9,984 |
| Unique aligned rows | 10,547 | 11,566 | 3,592 | 15,075 | 9,932 |

**Table S7:**
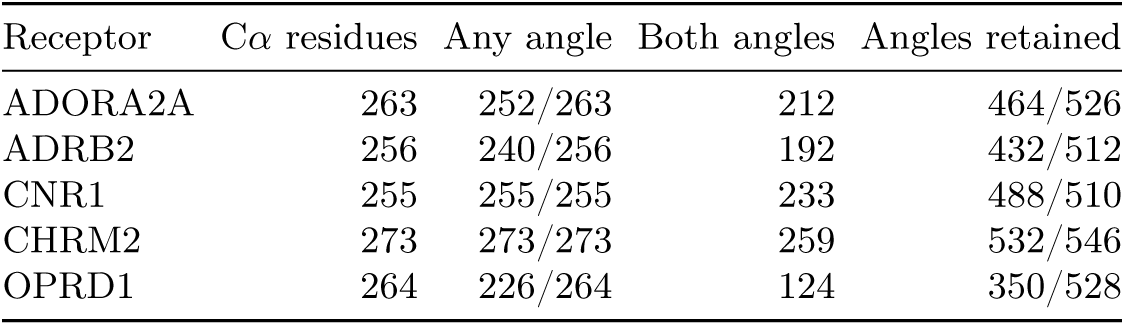
Coverage of the primary dPCA selection. Any and both refer to retained angles centered on a Cartesian residue. The denominator counts both angles at every Cartesian residue. A torsion is excluded if its defining atoms are missing or a peptide C–N distance falls outside 0.9–2.2 Å in any MD frame or any of the 800 AF2 models.

| Receptor | Cα residues | Any angle | Both angles | Angles retained |
|---|---|---|---|---|
| ADORA2A | 263 | 252/263 | 212 | 464/526 |
| ADRB2 | 256 | 240/256 | 192 | 432/512 |
| CNR1 | 255 | 255/255 | 233 | 488/510 |
| CHRM2 | 273 | 273/273 | 259 | 532/546 |
| OPRD1 | 264 | 226/264 | 124 | 350/528 |

### S4 Bootstrap diagnostics

### S5 Calibrated torsion divergence

### S6 Backbone torsion projections

Figures S1–S4 show the four remaining receptors in their own MD-fitted torsion spaces. The analysis uses receptor-specific torsions and axes, so coordinate values are comparable across depths within each receptor.

### S7 TM3–TM6 distance distributions

For each indicated TM3–TM6 pair, we measured the shortest distance from an arginine side-chain nitrogen (NE, NH1 or NH2) to an Asp/Glu carboxylate oxygen or, for OPRD1, to Thr OG1. We also measured the separation between the two C*α* atoms. We pooled all retained MD frames and used all 100 AF2 models at each cap. The plots show every retained MD frame and all AF2 models at each cap. These local distance distributions are descriptive activation proxies.

**Table S8:** Paired 32:320 minus comparator contrasts by resampling scheme. Each cell gives the observed difference, the bootstrap median, and the percentile interval from 500 draws. With 50-ns blocks, the last 125 frames of each replicate were not resampled but were kept in the observed estimate.

| Comparator | Resampling | *Δ* RMSIP | *Δ* RMSF correlation |
|---|---|---|---|
| 512:5120 | Seed only | +0.026/ + 0.025<br>[+0.014, +0.038] | +0.041/ + 0.041<br>[+0.014, +0.066] |
|  | MD, 25 ns | +0.026/ + 0.025<br>[+0.018, +0.031] | +0.041/ + 0.041<br>[+0.032, +0.049] |
|  | MD, 50 ns | +0.026/ + 0.024<br>[+0.017, +0.031] | +0.041/ + 0.038<br>[+0.028, +0.049] |
|  | Joint, 25 ns | +0.026/ + 0.025<br>[+0.012, +0.037] | +0.041/ + 0.041<br>[+0.012, +0.068] |
|  | Joint, 50 ns | +0.026/ + 0.025<br>[+0.011, +0.038] | +0.041/ + 0.036<br>[+0.009, +0.066] |
| 64:640 | Seed only | +0.014/ + 0.014<br>[+0.003, +0.025] | +0.038/ + 0.038<br>[+0.016, +0.061] |
|  | MD, 25 ns | +0.014/ + 0.014<br>[+0.010, +0.019] | +0.038/ + 0.038<br>[+0.034, +0.041] |
|  | MD, 50 ns | +0.014/ + 0.014<br>[+0.009, +0.019] | +0.038/ + 0.037<br>[+0.033, +0.041] |
|  | Joint, 25 ns | +0.014/ + 0.015<br>[+0.002, +0.027] | +0.038/ + 0.037<br>[+0.015, +0.060] |
|  | Joint, 50 ns | +0.014/ + 0.016<br>[+0.003, +0.029] | +0.038/ + 0.036<br>[+0.017, +0.061] |
| 16:160 | Seed only | +0.017/ + 0.008<br>[-0.008, +0.023] | +0.072/ + 0.068<br>[-0.017, +0.105] |
|  | MD, 25 ns | +0.017/ + 0.017<br>[+0.011, +0.022] | +0.072/ + 0.072<br>[+0.061, +0.083] |
|  | MD, 50 ns | +0.017/ + 0.016<br>[+0.010, +0.024] | +0.072/ + 0.073<br>[+0.056, +0.088] |
|  | Joint, 25 ns | +0.017/ + 0.008<br>[-0.007, +0.024] | +0.072/ + 0.068<br>[-0.016, +0.109] |
|  | Joint, 50 ns | +0.017/ + 0.009<br>[-0.007, +0.025] | +0.072/ + 0.065<br>[-0.023, +0.108] |

**Table S9:** Calibration of torsional JSD in bits across eight MSA caps. Reference samples contain 100 MD frames; P95 is the 95th percentile; Max. is the attainable ceiling for 100 AF2 models and the smoothed MD histogram. The primary set keeps torsions intact in every MD frame and every AF2 model; the broader set keeps torsions intact in MD only, so no AF2 JSD is defined for it.

|  | Primary (AF2-matched) |  |  |  |  | Broader (MD-eligible) |  |  |
| Receptor | Torsions | AF2 range | Random P95 | Window P95 | Max. | Torsions | Random P95 | Window P95 |
|---|---|---|---|---|---|---|---|---|
| ADORA2A | 464 | 0.557–0.847 | 0.110 | 0.682 | 0.871 | 526 | 0.131 | 0.711 |
| ADRB2 | 432 | 0.507–0.724 | 0.134 | 0.650 | 0.843 | 512 | 0.130 | 0.650 |
| CNR1 | 488 | 0.573–0.775 | 0.111 | 0.690 | 0.868 | 510 | 0.112 | 0.688 |
| CHRM2 | 532 | 0.628–0.766 | 0.111 | 0.704 | 0.869 | 545 | 0.113 | 0.700 |
| OPRD1 | 350 | 0.602–0.699 | 0.123 | 0.651 | 0.856 | 528 | 0.101 | 0.689 |

**Fig. S1:**
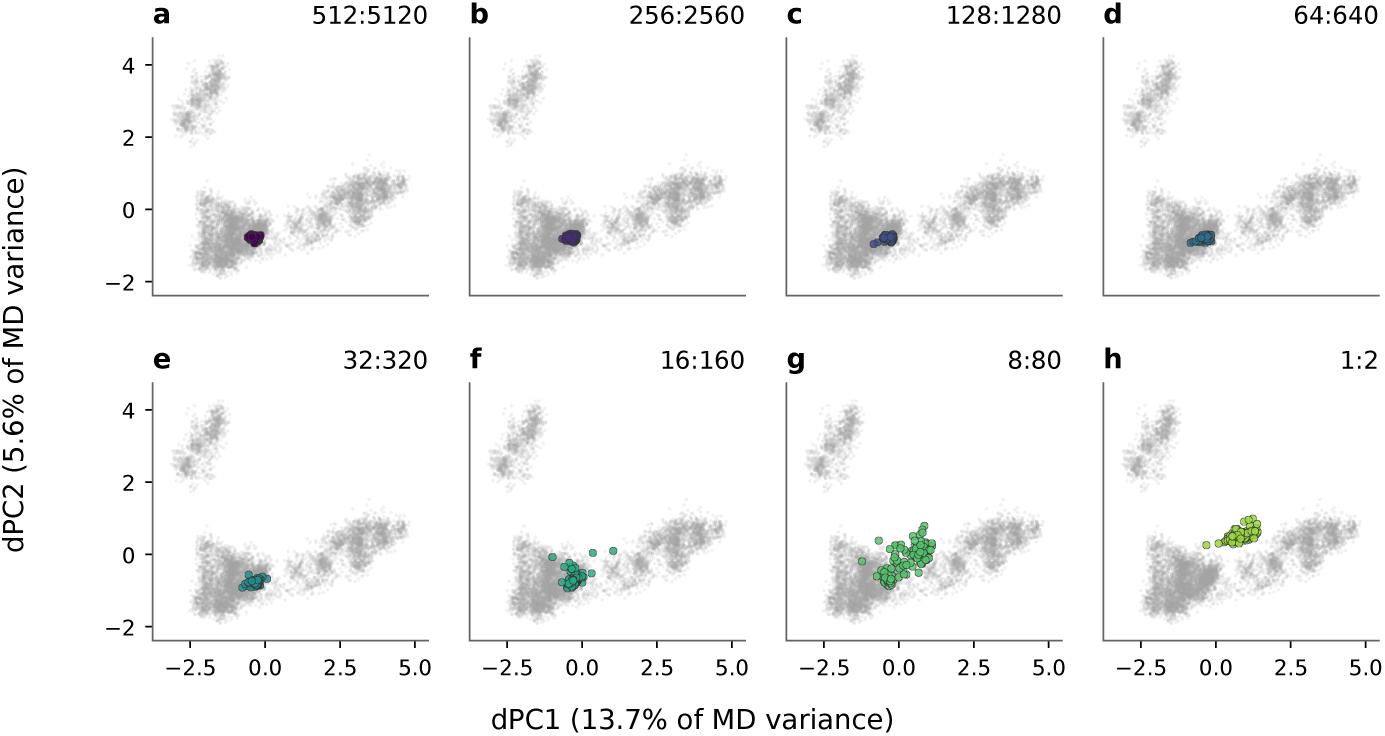
ADORA2A backbone dihedral PCA with the primary shared-residue torsions. MD frames (gray) and AF2 models are projected onto the first two dPCs fitted to that receptor’s MD. Each panel shows the 100 AF2 models at one MSA cap; AF2 models are coloured by MSA cap, from darkest at 512:5120 to lightest at 1:2.

**Fig. S2:**
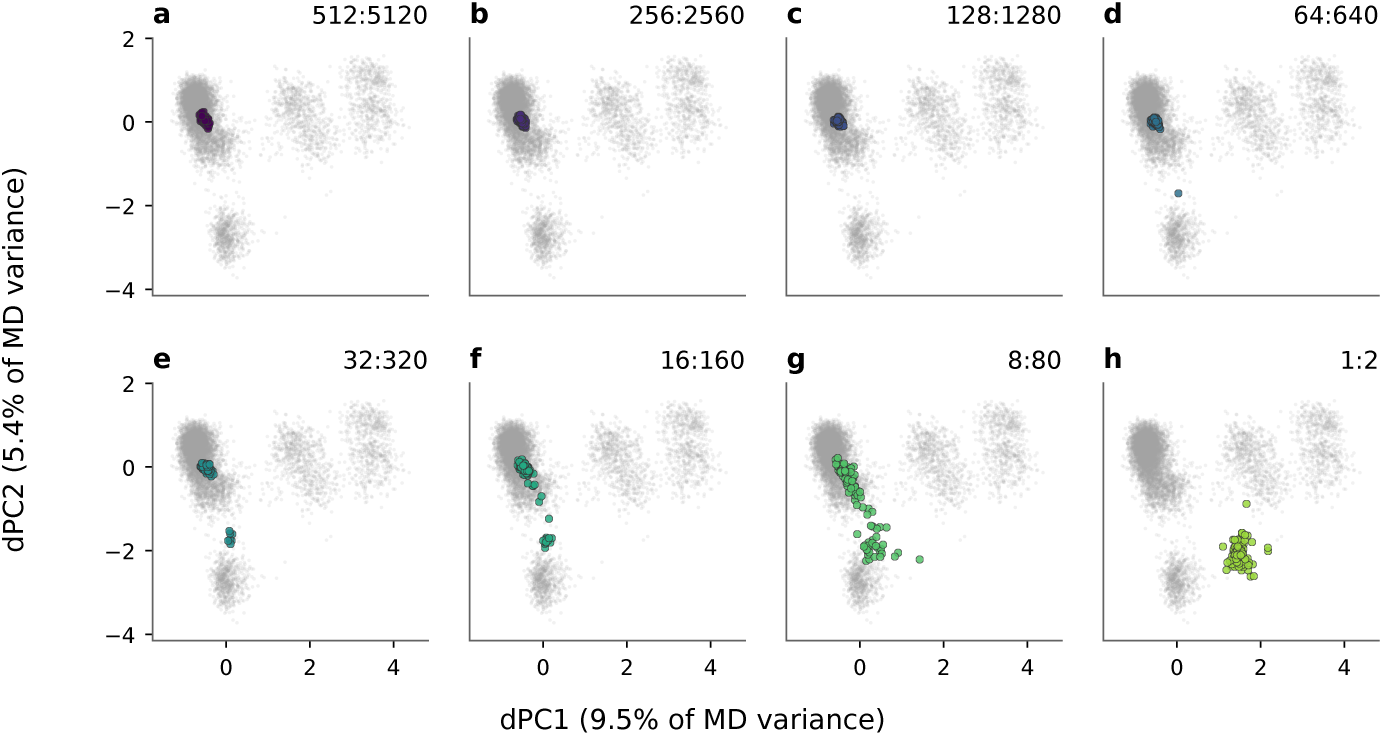
ADRB2 backbone dihedral PCA with the primary shared-residue torsions. MD frames (gray) and AF2 models are projected onto the first two dPCs fitted to that receptor’s MD. Each panel shows the 100 AF2 models at one MSA cap; AF2 models are coloured by MSA cap, from darkest at 512:5120 to lightest at 1:2.

**Fig. S3:**
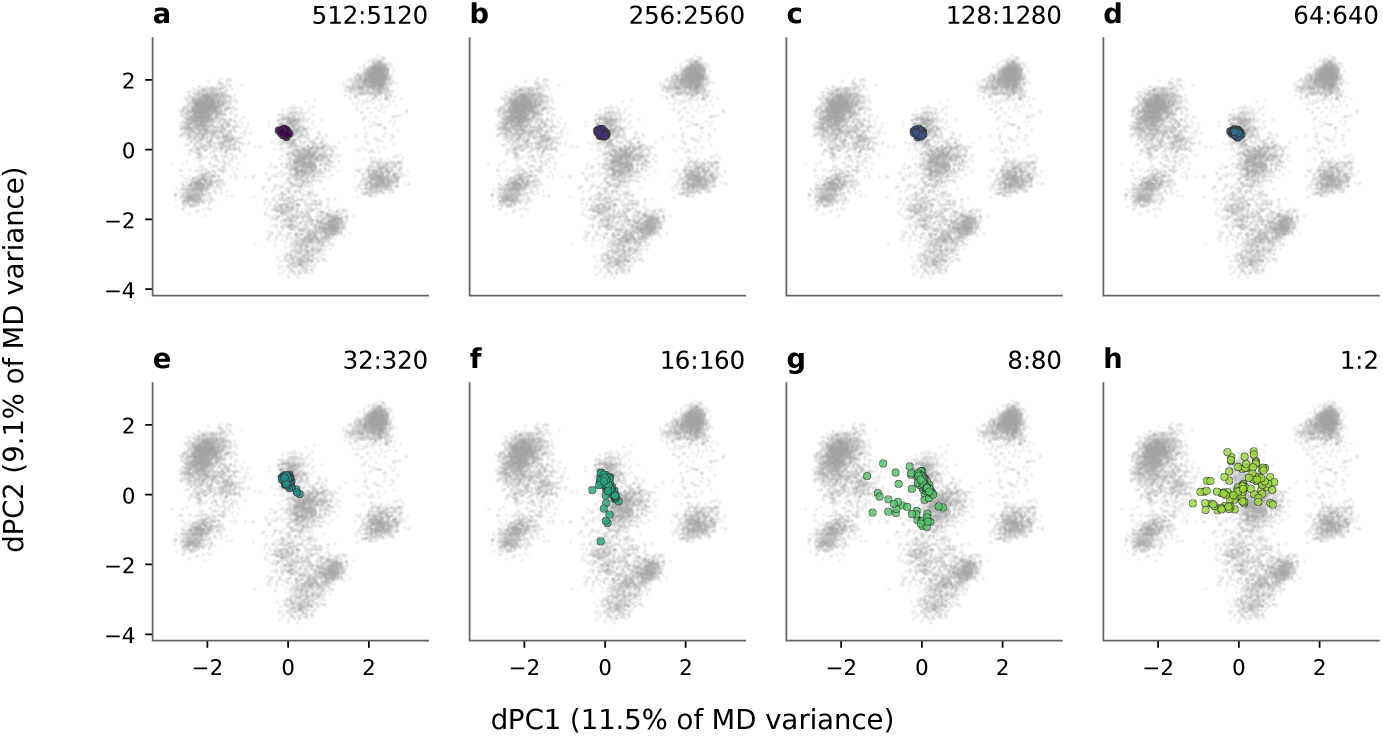
CNR1 backbone dihedral PCA with the primary shared-residue torsions. MD frames (gray) and AF2 models are projected onto the first two dPCs fitted to that receptor’s MD. Each panel shows the 100 AF2 models at one MSA cap; AF2 models are coloured by MSA cap, from darkest at 512:5120 to lightest at 1:2.

**Fig. S4:**
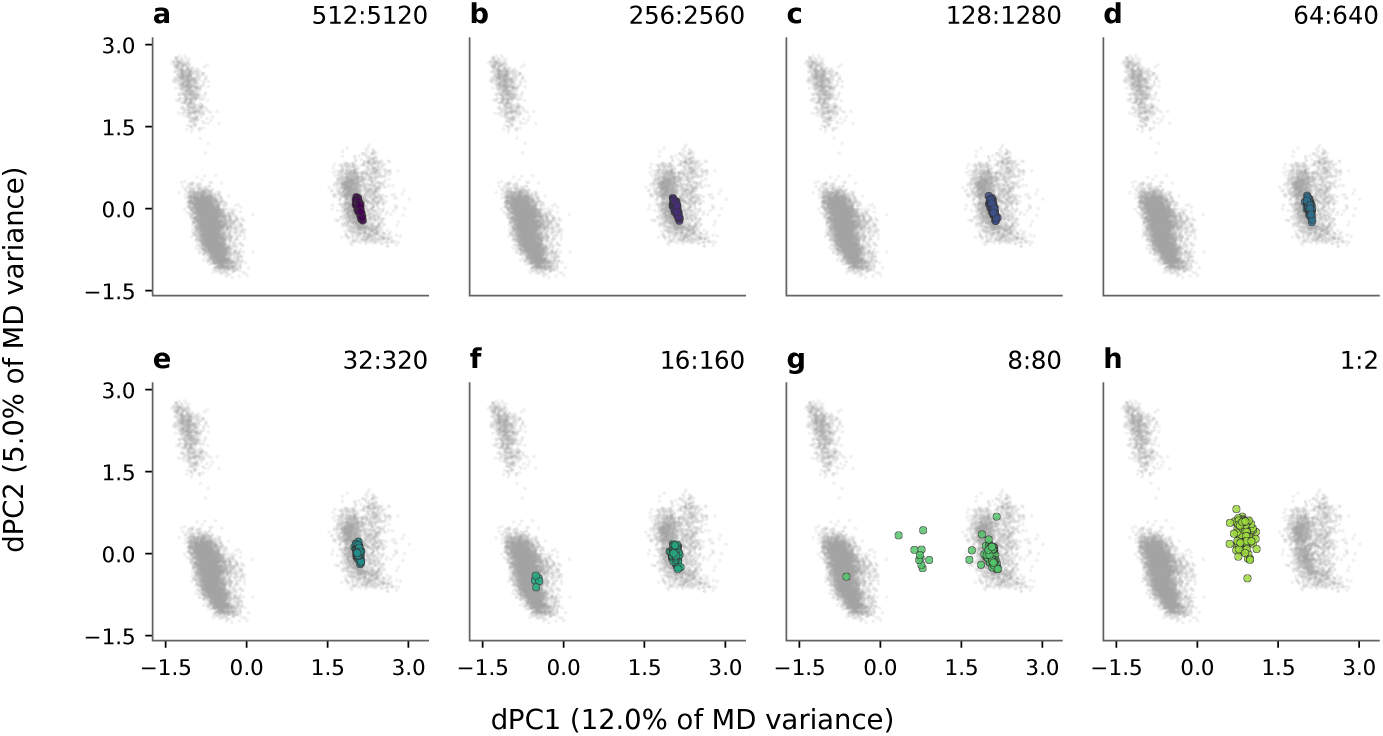
OPRD1 backbone dihedral PCA with the primary shared-residue torsions. MD frames (gray) and AF2 models are projected onto the first two dPCs fitted to that receptor’s MD. Each panel shows the 100 AF2 models at one MSA cap; AF2 models are coloured by MSA cap, from darkest at 512:5120 to lightest at 1:2.

**Fig. S5:**
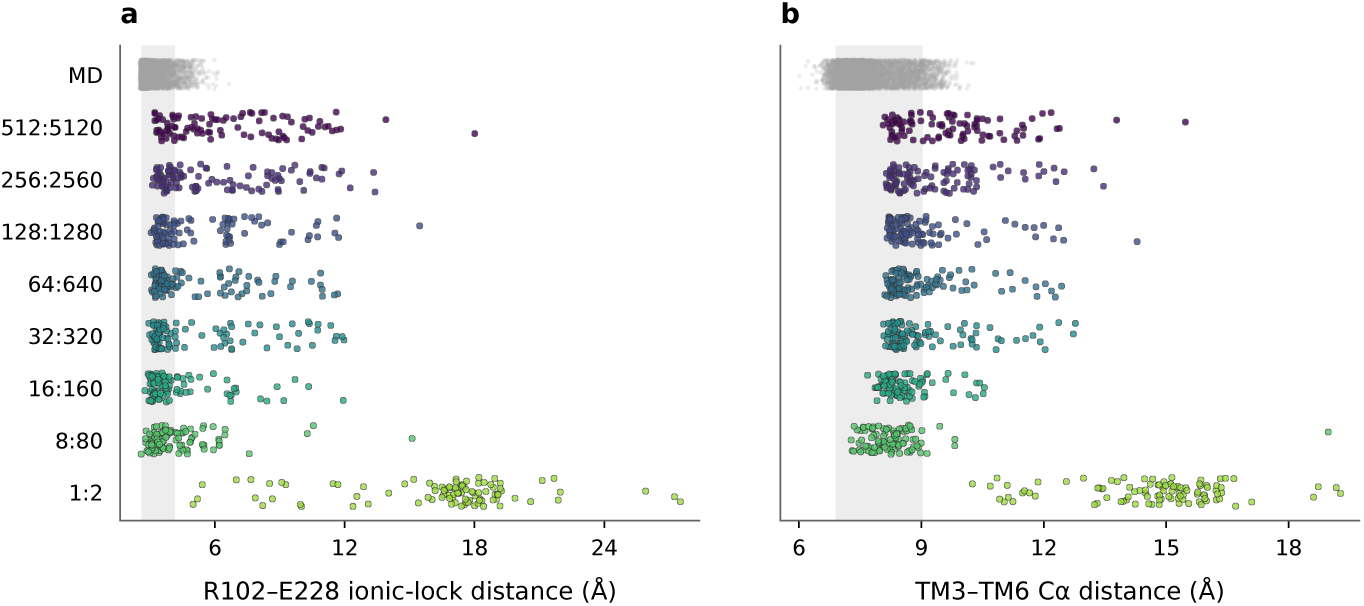
ADORA2A TM3–TM6 side-chain contact distance (a) and C*α* separation (b). Gray points show MD frames, and the light gray band spans the MD 5th–95th percentiles. AF2 models are coloured by MSA cap, from darkest at 512:5120 to lightest at 1:2. Broken axes skip empty intervals.

**Fig. S6:**
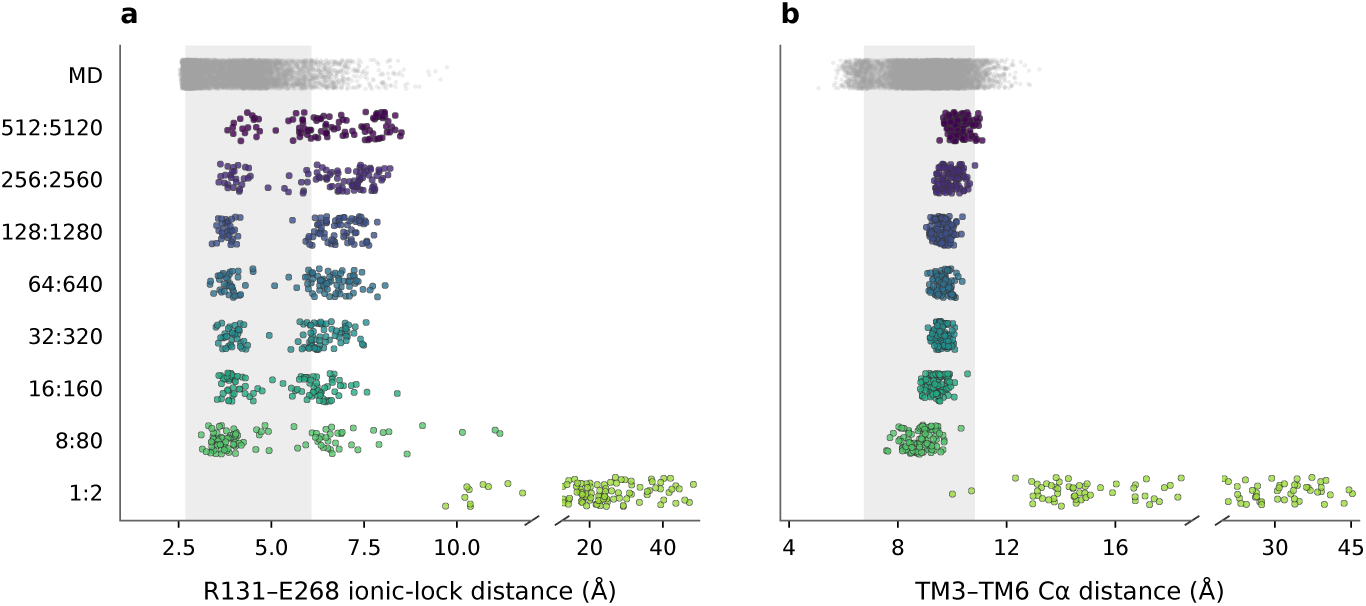
ADRB2 TM3–TM6 side-chain contact distance (a) and C*α* separation (b). Gray points show MD frames, and the light gray band spans the MD 5th–95th percentiles. AF2 models are coloured by MSA cap, from darkest at 512:5120 to lightest at 1:2. Broken axes skip empty intervals.

**Fig. S7:**
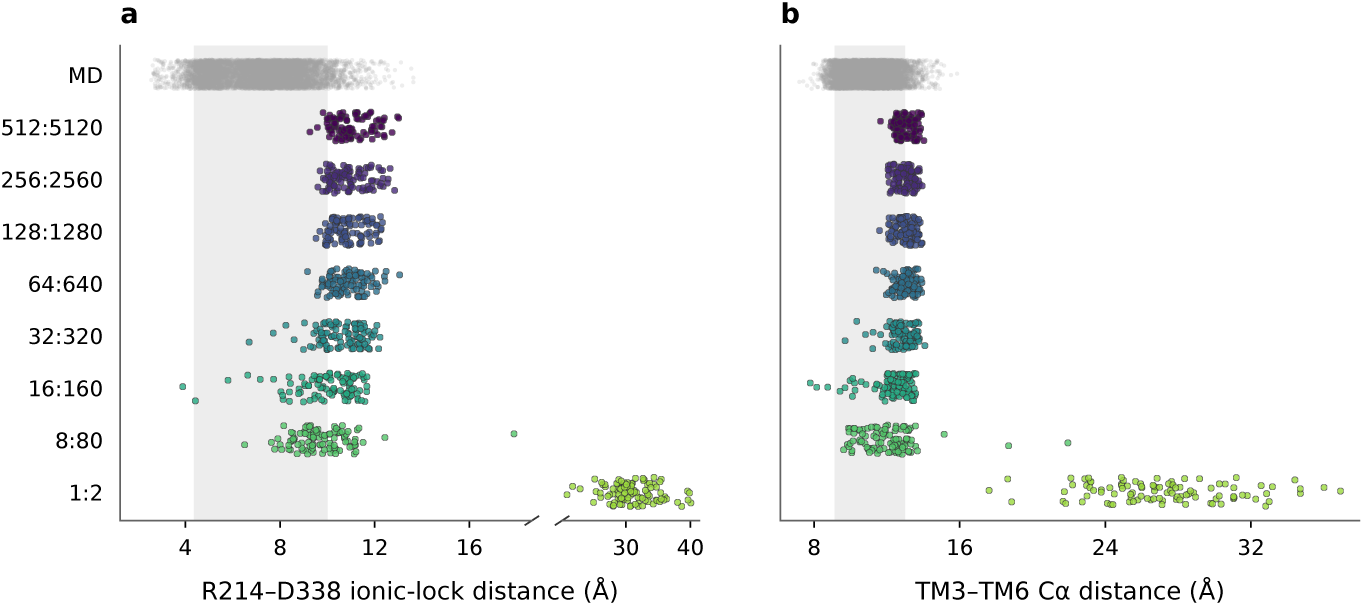
CNR1 TM3–TM6 side-chain contact distance (a) and C*α* separation (b). Gray points show MD frames, and the light gray band spans the MD 5th–95th percentiles. AF2 models are coloured by MSA cap, from darkest at 512:5120 to lightest at 1:2. Broken axes skip empty intervals.

**Fig. S8:**
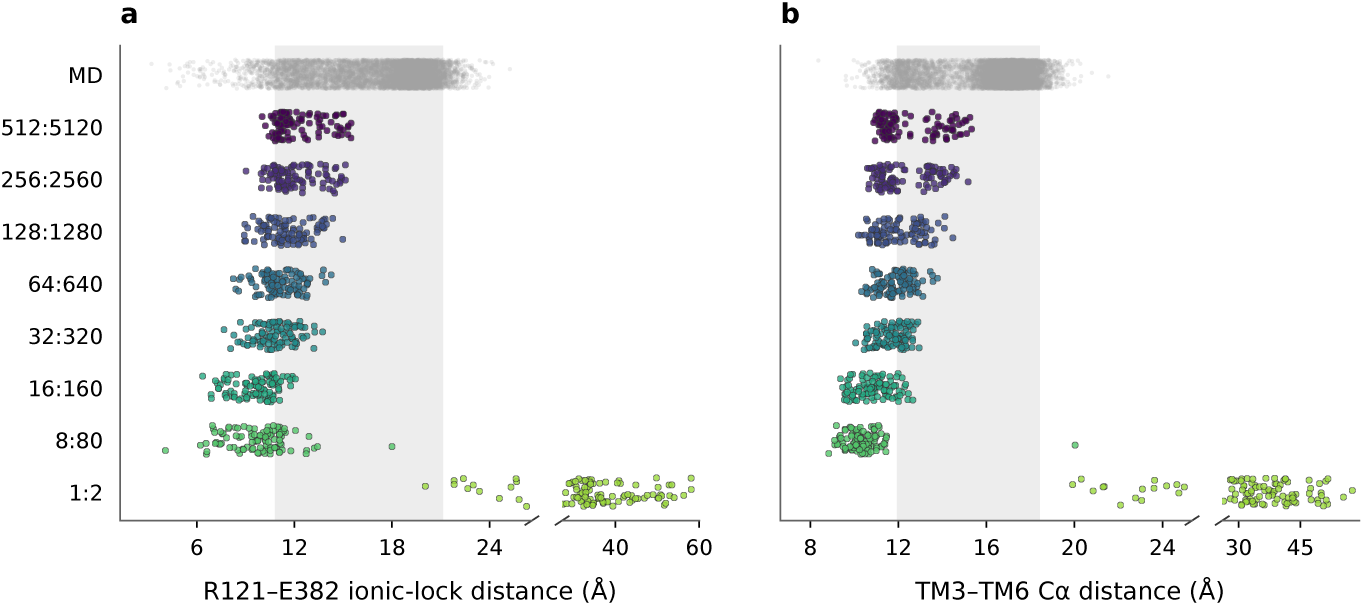
CHRM2 TM3–TM6 side-chain contact distance (a) and C*α* separation (b). Gray points show MD frames, and the light gray band spans the MD 5th–95th percentiles. AF2 models are coloured by MSA cap, from darkest at 512:5120 to lightest at 1:2. Broken axes skip empty intervals.

**Fig. S9:**
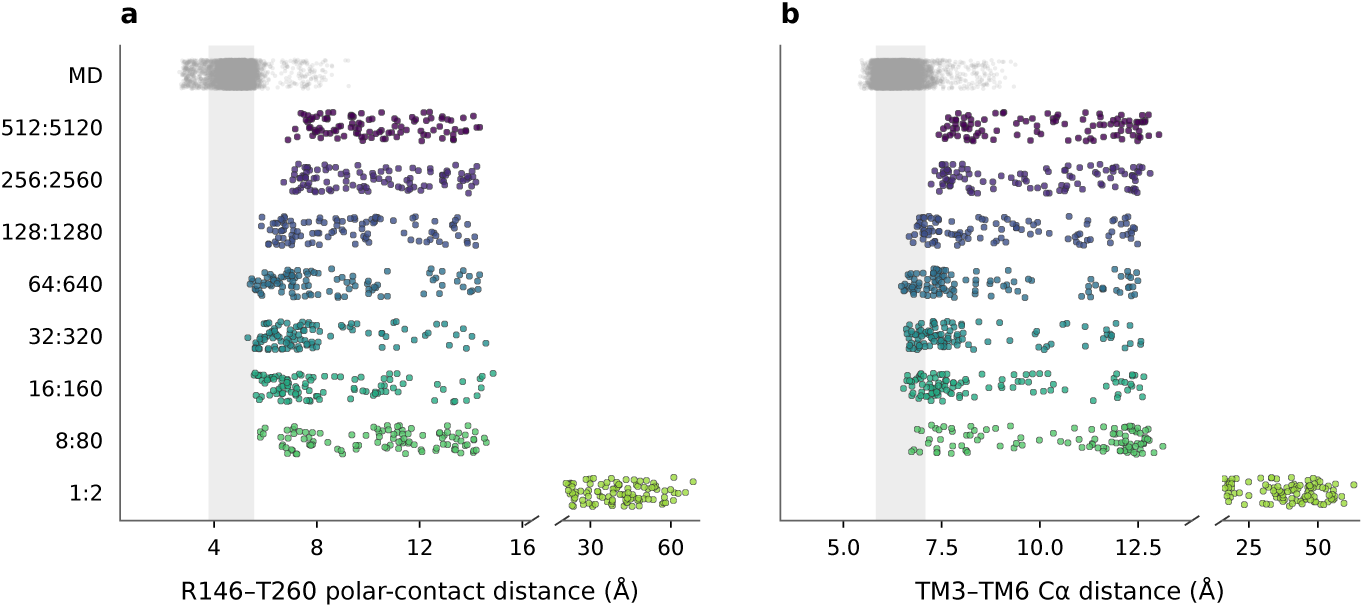
OPRD1 TM3–TM6 side-chain contact distance (a) and C*α* separation (b). Gray points show MD frames, and the light gray band spans the MD 5th–95th percentiles. AF2 models are coloured by MSA cap, from darkest at 512:5120 to lightest at 1:2. Broken axes skip empty intervals.

